# Targeting SGLT1 enhances CFTR modulator–mediated fluid secretion in F508del human lung organoids suggesting safer quadra-combination therapy of cystic fibrosis

**DOI:** 10.64898/2026.12.20.775635

**Authors:** Hiroyuki Hirai, Kathleen Boyne, You-Yang Zhao

**Affiliations:** Section for Injury Repair and Regeneration Research, Stanley Manne Children’s Research Institute, Ann & Robert H. Lurie Children’s Hospital of Chicago, Chicago, IL 60611; Department of Pediatrics, Division of Critical Care, Northwestern University Feinberg School of Medicine, Chicago, IL 60611, USA; Department of Pediatrics, Division of Pulmonary and Sleep Medicine, Northwestern University Feinberg School of Medicine, Chicago, IL 60611, USA; Genetic Medicine and Nanotechnology Development Center (GeneMeNDer), Stanley Manne Children’s Research Institute, Ann & Robert H. Lurie Children’s Hospital of Chicago, Chicago, IL 60611, USA; Departments of Pharmacology and Medicine, Northwestern University Feinberg School of Medicine, Chicago, IL 60611, USA; Feinberg Cardiovascular and Renal Research Institute, Northwestern University Feinberg School of Medicine, Chicago, IL 60611, USA

## Abstract

Cystic fibrosis (CF) is caused by pathogenic variants in the *CFTR* gene, with *F508del* representing the most prevalent variant causing a Class II defect characterized by impaired protein folding and trafficking. The recent development of CFTR modulator therapies, including the triple combination elexacaftor–tezacaftor–ivacaftor (ETI; Trikafta), has markedly improved outcomes for many patients carrying Class II mutations as well as Class III, IV and V mutations. However, ETI therapy can have significant adverse effects with severe risks of liver damage, mental health shifts, and eye cataracts. Here, using human proximal lung organoids (HLOs) derived from pluripotent stem cells carrying the *F508del/F508del* mutation, we assessed the effects of sodium/glucose cotransporter (SGLT) inhibitors on CFTR-dependent fluid secretion using a forskolin-stimulated swelling assay. We found that inhibition of SGLT1 with non-selective SGLT inhibitor Phlorizin or SGLT1-selective inhibitor Mizagliflozin or KGA-2727 but not SGLT2-selective inhibitor Sotagliflozin enhanced ETI-mediated swelling responses, enabling functional activity at a markedly reduced ETI concentration (1/125), suggesting a synergistic effect between CFTR-directed therapy and SGLT1 inhibitor. Western blotting showed a marked increase of SGLT1 expression in *F508del/F508del* HLOs. These findings suggest that targeting epithelial sodium transporters such as SGLT1 may complement CFTR modulator therapy and enhance functional rescue of CFTR in Class II CF. This approach provides a potential strategy to improve therapeutic responses while reducing the required dose of CFTR modulators. Thus, the quadra-combination therapy, combining lower doses of ETI and a SGLT1 inhibitor, may be an effective and safer therapy for CF.

## Introduction

Cystic fibrosis (CF) is a life-limiting autosomal recessive disease caused by mutations in the *CFTR* gene, resulting in impaired epithelial ion transport and progressive obstructive lung disease (1). Among the major classes of *CFTR* mutations, Class II mutations, including the common *F508del* variant, are characterized by defective protein folding and intracellular trafficking, leading to reduced CFTR expression at the plasma membrane and impaired chloride transport. The development of highly effective CFTR modulator therapies has transformed the treatment landscape of CF. In particular, the triple-combination therapy elexacaftor–tezacaftor–ivacaftor (ETI; Trikafta) has substantially improved clinical outcomes in individuals carrying at least one *F508del* allele, which represents the most common CF-causing mutation worldwide (2, 3). However, CFTR rescue by ETI remains incomplete, and substantial variability in therapeutic responses persists among patients. More importantly, ETI therapy has been associated with significant adverse effects, s including severe risks of liver damage, neuropsychiatric events, intracranial hypertension, and cataracts (4–8). These limitations highlight the need for complementary therapeutic strategies capable of augmenting CFTR modulator efficacy at lower and safer doses.

Human proximal lung organoids (HLOs) derived from pluripotent stem cells provide a physiologically relevant platform for evaluating CFTR function. In response to forskolin stimulation, wild-type organoids undergo rapid swelling due to CFTR-mediated fluid secretion, whereas CF-derived organoids display markedly reduced swelling responses, allowing quantitative assessment of mutation-specific defects and therapeutic responses (9, 10). Emerging evidence suggests that epithelial fluid homeostasis is regulated not only by CFTR but also by multiple sodium transport pathways. Sodium-dependent glucose cotransporter 1 (SGLT1), is expressed in several epithelial tissues including the lung, and contributes to epithelial sodium and fluid transport (11–13). We previously demonstrated that pharmacological inhibition of SGLT with non-selective inhibitor or SGLT2-selective inhibitor enhances fluid secretion in CF HLOs and partially restores swelling responses in HLOs carrying Class II CFTR mutations (10). Thus, we hypothesize that low doses of ETI and SGLT inhibitor can synergistically enhance CFTR function, leading to a safer and equally effective therapy for CF.

In the present study, we utilized HLOs derived from pluripotent stem cells carrying the homozygous *F508del/F508del* mutation to investigate the combined effects of a low dose of CFTR modulators and SGLT inhibitor. We show that pharmacological inhibition of SGLT1 but not SGLT2 enhances ETI-mediated fluid secretion under substantially reduced ETI concentration (1:125 dilution). These findings provide a safer and effective quadra-combination therapy of CF to improve therapeutic responses while reducing the required dose of CFTR modulators.

## Results

### Derivation of HLOs from iPSCs carrying a Class II *CFTR* mutation

Human iPSCs carrying the Class II *CFTR* mutation *F508del/F508del* and isogenic corrected controls were differentiated into proximal lung organoids using a stepwise differentiation protocol (Figure 1A). Cells were sequentially induced through definitive endoderm, anterior foregut endoderm, and lung epithelial progenitor stages under defined 2D culture conditions and subsequently transitioned to 3D culture for organoid formation and maturation. Differentiated organoids exhibited morphological features consistent with proximal lung organoids. Immunofluorescent staining demonstrated robust expression of the airway epithelial marker EpCAM and the basal cell marker p63 in both cWT/cWT and *F508del/F508del* HLOs (Figure 1B), confirming successful differentiation into proximal airway epithelial lineage cells irrespective of *CFTR* genotype. Western blotting demonstrated a marked increase of SGLT1 expression in *F508del/F508del* mutant HLOs compared to cWT/cWT HLOs (Figure 1C).

**Figure 1.**
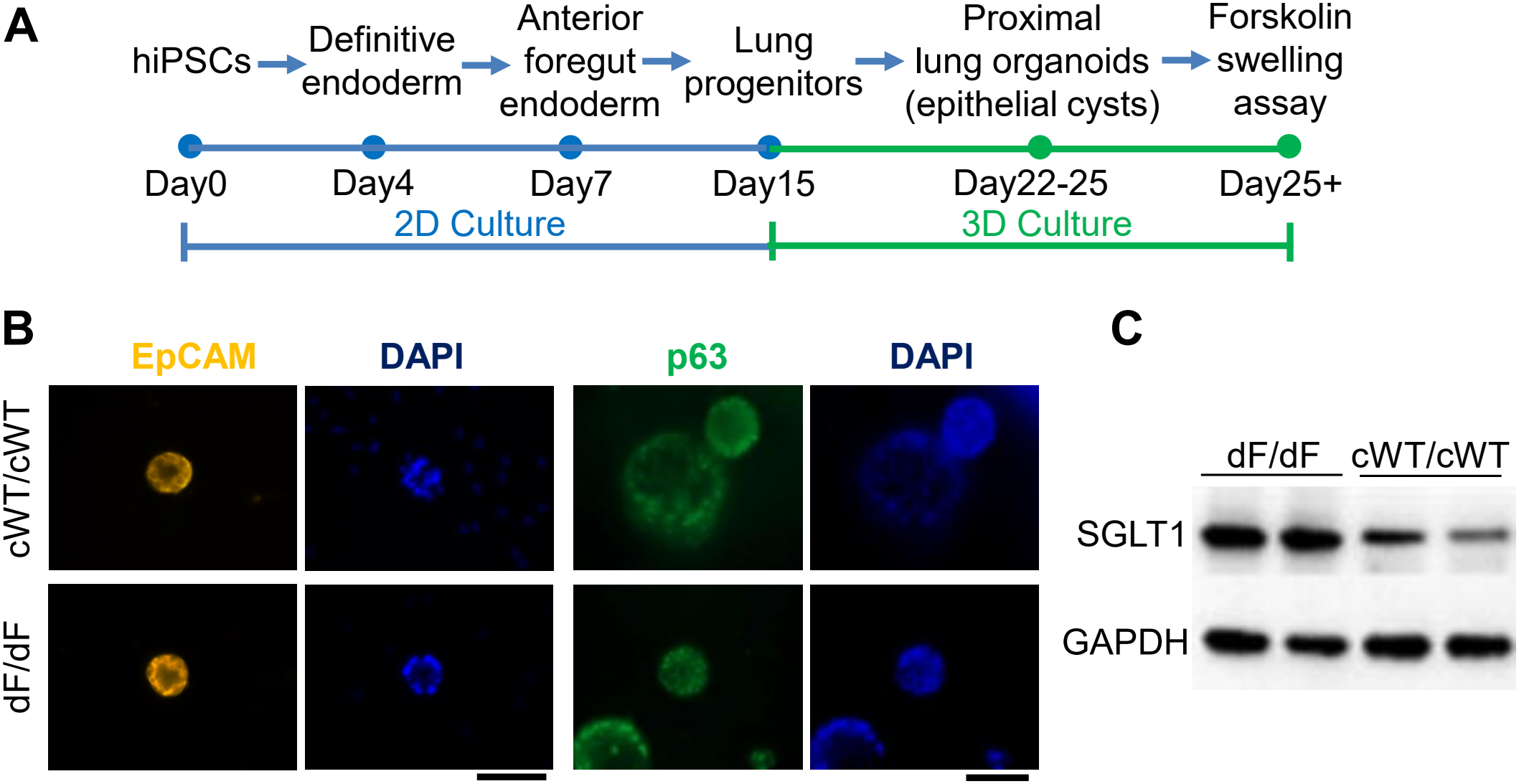
Generation of proximal lung organoids from cystic fibrosis patient-derived iPSCs carrying Class II CFTR mutations. (**A**) Schematic overview of differentiation from human iPSCs to proximal lung organoids via anterior foregut endoderm under 2D and 3D culture conditions. (**B**) Representative immunofluorescence staining for p63 (green) and EpCAM (yellow) in proximal lung organoids derived from iPSCs carrying the *F508del/F508del* mutation or isogenic corrected controls (cWT/cWT) at day 22 of differentiation. Nuclei were counterstained with DAPI (blue). Scale bar: 100 µm. (**C**) Representative Western blot analysis of protein expression in cWT/cWT and *F508del/F508del* (dF/dF) HLOs.

### Phlorizin treatment enhances low dose of ETI-mediated swelling responses in HLOs carrying the Class II *CFTR* mutation

*F508del/F508del* mutant HLOs were subject to a forskolin-induced swelling assay to evaluate CFTR-dependent fluid secretion. As expected, ETI treatment at an in-vitro concentration associated with clinical response in patients (3 µM Elexacaftor, 3 µM Tezacaftor, and 100 nM Ivacaftor) (14) significantly increased organoid swelling compared with forskolin alone (∼2.6-fold increase) (Figure 2A, B). In contrast, dilution of ETI by 125-fold markedly reduced the swelling response (∼2-fold increase) (Figure 2A, C), indicating diminished functional rescue of *F508del*-CFTR under a reduced modulator concentration.

**Figure 2.**
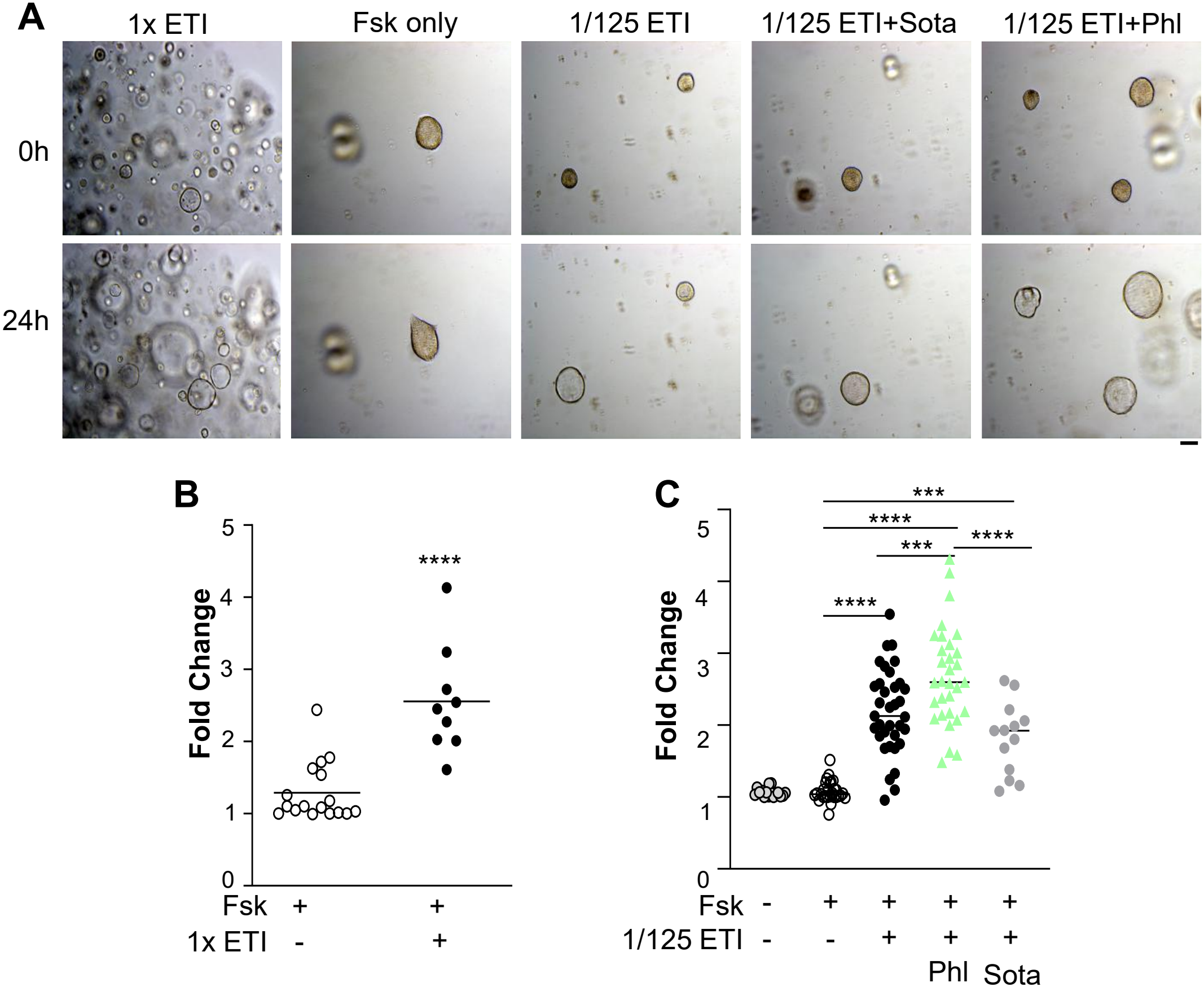
Phlorizin but not Sotagliflozin treatment enhances low dose of CFTR modulator–mediated swelling in proximal lung organoids carrying the Class II CFTR mutation. (**A**) Representative time-lapse phase contrast micrographs of forskolin-induced swelling in *F508del/F508del* mutant HLOs treated with various agents, 1x ETI (i.e., 3 µM elexacaftor, 3 µM tezacaftor, and 100 nM ivacaftor), 125-fold diluted ETI (1/125 ETI, 0.8 nM ivacaftor, 0.024 µM elexacaftor, and 0.024 µM tezacaftor), and 1/125 ETI with either Phlorizin (Phl, 20µM), or Sotagliflozin (Sota, 20µM). Scale bar, 100 µm. (**B**) Quantification of forskolin-induced swelling in *F508del/F508del* mutant HLOs at 24h post-treatment with vehicle (Fsk) or 1xETI. ****, P < 0.0001, unpaired t test. (**C**) Quantification of forskolin-induced swelling in *F508del/F508del* mutant HLOs at 24h post-treatment with vehicle (Fsk) or 1/125 ETI, or 1/125 ETI with either phlorizin (Phl) (20µM) or Sotagliflozin (Sota) (20µM). ***, P < 0.001; ****, P < 0.0001. One-way ANOVA with Dunnett’s multiple-comparisons test.

To determine whether modulation of SGLT activity enhances CFTR rescue under reduced ETI concentration, HLOs were treated with the non-selective SGLT inhibitor Phlorizin (15,16) in combination with 125-fold diluted ETI. Co-treatment with Phlorizin significantly increased swelling responses compared with diluted ETI alone, which completely restored the swelling responses to the levels seen with undiluted ETI alone (Figure 2A, C). However, co-treatment of Sotagliflozin (a SGLT2-selective inhibitor, 20-fold higher selectivity for SGLT2 over SGLT1) (17) with 125-fold diluted ETI did not increase the swelling responses but rather unexpectedly trended toward decreased swelling compared to diluted ETI alone (Figure 2A, C).

### SGLT1 inhibition augments ETI-mediated swelling in *F508del*/*F508del* mutant HLOs

We next tested the effects of SGLT1-selective inhibitors. Co-treatment with 10 µM KGA-2727, which prefers SGLT1 over SGLT2 by 140-fold in human (18) and 125-fold diluted ETI restored the swelling responses, but higher concentrations of KGA-2727 had no enhancement effects (Figure 3). Treatment with KGA-2727 alone at various concentrations induced only a negligible increase of the swelling (Figure 3B). We further assessed the effects of another SGLT1-selective inhibitor, Mizagliflozin, which exhibits approximately 300-fold greater selectivity for SGLT1 than SGLT2 (19). Co-treatment of Mizagliflozin with 125-fold diluted ETI also restored the swelling responses (Figure 4). Treatment with Mizagliflozin alone at various concentrations induced only a marginal increase of the swelling (Figure 4B). Together, these data demonstrate that selective SGLT1 inhibition completely restores the reduced swelling responses associated with low-dose ETI treatment, indicating that SGLT1 inhibition enhances the functional response to CFTR modulator therapy in *F508del/F508del* HLOs.

**Figure 3.**
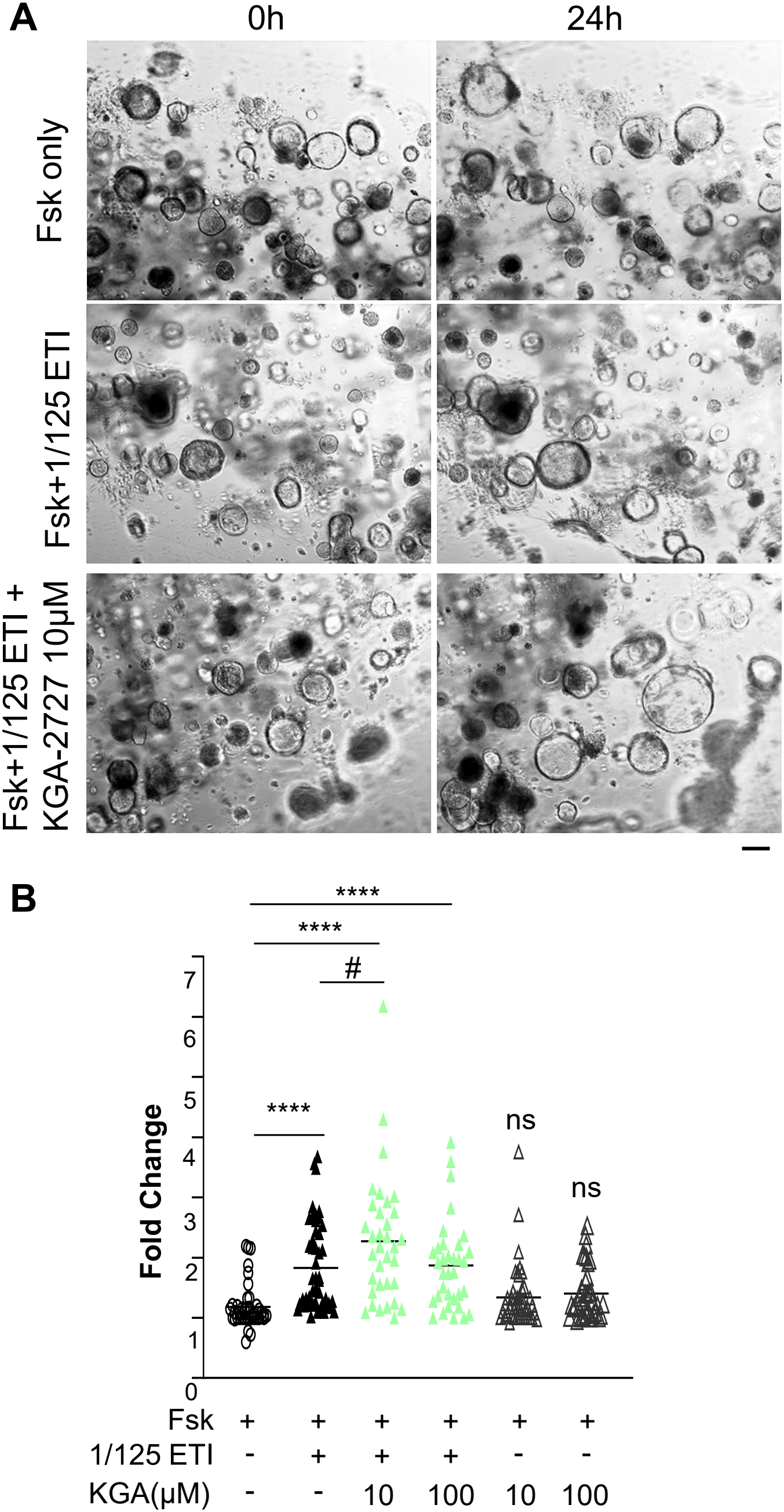
SGLT1-selective inhibitor KGA-2727 treatment restores low dose of CFTR modulator–mediated swelling responses in *F508del/F508del* mutant HLOs. (**A**) Representative time-lapse phase contrast micrographs of forskolin-induced swelling in *F508del/F508del* mutant HLOs treated with various agents. Scale bar, 100 µm. (B) Quantification of forskolin-induced swelling in *F508del/F508del* mutant HLOs at 24h post-treatment with vehicle (Fsk), 1/125 ETI, or 1/125 ETI with KGA-2727 (KGA), and KGA alone. ****, P < 0.0001; ns, not significant versus the Fsk-only group. One-way ANOVA with Dunnett’s multiple-comparisons test. ^#^, P < 0.05. One-way ANOVA with Dunnett’s multiple-comparisons test.

**Figure 4.**
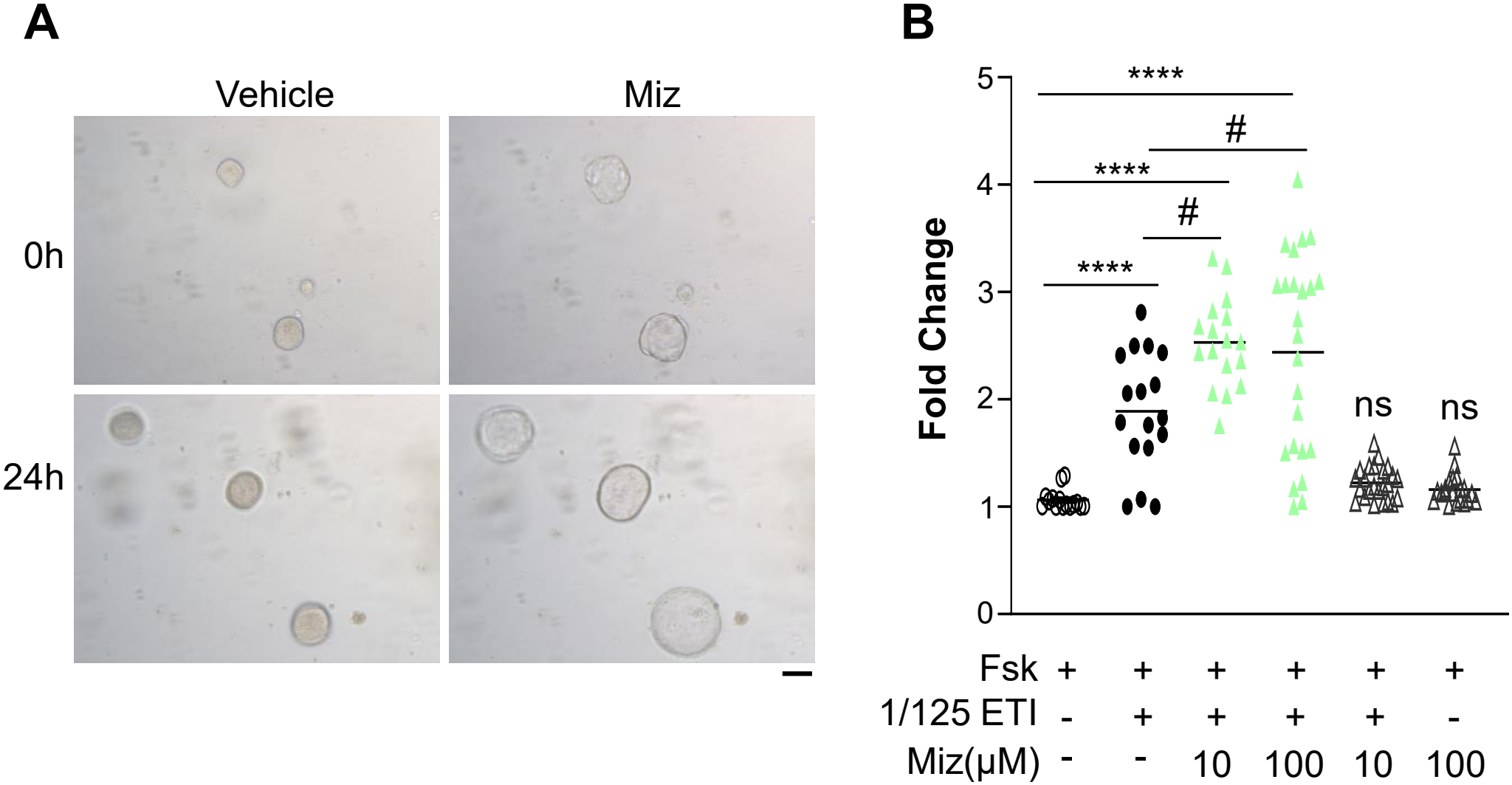
SGLT1-selective inhibitor Mizagliflozin treatment augments low dose of CFTR modulator–mediated swelling responses in *F508del/F508del* mutant HLOs. (**A**) Representative time-lapse phase contrast micrographs of forskolin-induced swelling in *F508del/F508del* HLOs treated with 125-fold dilated ETI (1/125 ETI), 1/125ETI+Mizagliflozin or Mizagliflozin alone. (**B**) Quantification of forskolin-induced swelling in *F508del/F508del* HLOs treated with 125-fold diluted ETI in the presence or absence of various concentration of Mizagliflozin (Miz) and also Mizagliflozin alone. ****, P < 0.0001; ns, not significant versus the Fsk-only group. One-way ANOVA with Dunnett’s multiple-comparisons test. ^#^, P < 0.05. One-way ANOVA with Dunnett’s multiple-comparisons test.

## Discussion

In the present study, we demonstrate that modulation of SGLT1 synergistically enhances CFTR modulator–mediated functional rescue in HLOs carrying the Class II *CFTR* mutation *F508del/F508del*. Using a human lung organoid model derived from CF patients with Class II mutation and a quantitative forskolin-induced swelling assay, we show that inhibition of SGLT1 restores the responsiveness of reduced concentration of ETI. These studies suggest quadra-combinations of SGLT1-specific inhibitor or SGLT1/2 dual inhibitor with low concentration of ETI is a safer and effective therapy for patients with CF.

Consistent with a previous study (10), SGLT1 expression was markedly increased in *F508del/F508del* mutant HLOs. We found that pharmacological inhibition of SGLT1 with either Mizagliflozin or KGA-2727 significantly enhanced swelling responses in the mutant HLOs treated with low-dose ETI. Importantly, swelling responses with the combination treatment of 125-fold diluted ETI and Mizagliflozin or KGA-2727 reached the levels similar to standard 1x ETI treatment. Mizagliflozin or KGA-2727 alone does not enhance the swelling response. But, combination treatment with diluted ETI and SGLT2 inhibitor Sotagliflozin did not have this synergistic effect although previous study shows Sotagliflozin alone induces a small but significant increase of swelling response in similar *F508del/F508del* mutant HLOs (10). These data demonstrate the synergistic effects of SGLT inhibition and low doses of ETI on CFTR functional restoration are SGLT1 inhibition-dependent. Although the precise mechanisms require further investigation, SGLT1 inhibition may alter epithelial sodium handling and thereby facilitate fluid secretion under conditions in which CFTR rescue is incomplete.

Our results support an emerging view that cystic fibrosis is not solely a disorder of CFTR dysfunction but rather a disease involving coordinated dysregulation of multiple ion transport pathways (20–22). While restoration of CFTR activity remains the primary therapeutic objective, modulation of parallel sodium transport mechanisms may improve airway hydration and amplify the functional benefits achieved through CFTR rescue. In this context, combined targeting of CFTR, SGLT1, and/or other ion transporters may represent a rational therapeutic strategy for CF.

ETI has transformed the treatment landscape for CF and remains one of the most effective CFTR-directed therapies currently available, demonstrating benefit across an increasingly broad range of responsive CFTR variants, including but not longer limited to *F508del* (23, 24). Nevertheless, restoration of CFTR function remains incomplete, and substantial inter-individual variability in treatment responses has been reported (25, 26). Therefore, development of complementary approaches that augment the efficacy of CFTR modulators remains an important goal. Our findings suggest that targeting epithelial sodium transporters such as SGLT1 represents one such strategy. It is possible the limitation of the HLO swelling assay, combination of SGLT1/2 dual inhibitor or SGLT1-specific inhibitor and diluted ETI reached full but not much greater swelling responses seen with 1x ETI dose. Future study is warranted to determine if combination of SGLT1/2 dual inhibitor or SGLT1-specific inhibitor and ETI at various low doses will achieve better efficacy in animal models than standard 1x ETI dose, and therefore provide a safer (because of low dose of ETI) and more effective therapeutic approach for CF.

An important strength of this study is the use of HLOs derived from CF patients with *F508del/F508del* mutation, which permit direct evaluation of mutation-specific therapeutic responses in a physiologically relevant human model. Moreover, the forskolin-induced swelling assay provides a quantitative functional readout that enables systematic assessment of combination therapies targeting epithelial ion transporters. However, several limitations should be acknowledged. First, these studies were performed in vitro using organoid cultures and do not directly address *in vivo* efficacy. Second, the molecular pathways linking CFTR rescue to altered sodium transport remain incompletely understood. Third, the therapeutic effectiveness of SGLT1 inhibitors or SGLT1/2 dual inhibitors may vary across epithelial tissues and CFTR mutation backgrounds. Further studies using primary airway epithelial cultures and animal models will be required to establish the translational relevance of these findings. Fourth, the swelling response was only tested in HLOs with Class II mutations. It is unknown whether it is similarly effective in HLOs with other Class mutations including Class III, IV and V mutations.

In conclusion, our study identifies epithelial sodium transport as a modifiable regulator of CFTR-dependent fluid secretion in CF with Class II mutation. Inhibition of SGLT1 restores the HLO swelling responses to low-dose ETI. These findings support combined modulation of CFTR with a low and safer dose of ETI and SGLT1 inhibitor as a potential strategy to achieve safer and effective treatment of CF and possibly improve therapeutic responses in individuals carrying the *F508del* CFTR mutation as well as other mutations.

## Acknowledgement

None

## Author contributions

Conceptualization: H.H., Y.Y.Z.

Formal Analysis: H.H., Y.Y.Z.

Data Curation: H.H., Y.Y.Z.

Investigation: H.H.

Methodology: H.H.

Funding Acquisition: H.H., Y.Y.Z.

Supervision: Y.Y.Z.

Writing Original: H.H.

Writing-Review & Editing: K.B., Y.Y.Z.

Approved final version: H.H., K.B., Y.Y.Z.

## Experimental Procedures

### Differentiation of definitive endoderm from iPSCs

Human iPSCs were dissociated into single cells using Gentle Cell Dissociation Reagent (STEMCELL Technologies) and plated onto Matrigel-coated culture plates in mTeSR1 medium (STEMCELL Technologies) supplemented with 10 µM Y-27632 for 24 h. Cells were subsequently differentiated into definitive endoderm using the STEMdiff Definitive Endoderm Kit (STEMCELL Technologies) according to the manufacturer’s instructions for 72 h.

### Differentiation of anterior foregut endoderm from definitive endoderm

Definitive endoderm cells were cultured for 72 h in anterior foregut endoderm differentiation medium consisting of Ham’s F-12 and IMDM supplemented with B27 (1x), N2 (1x), 0.1% bovine serum albumin (BSA), 1-thioglycerol (0.05%), GlutaMAX, and 1% penicillin–streptomycin (designated as “basal medium with supplements”). The medium was further supplemented with 50 µg/ml L-ascorbic acid, 10 µM SB431542, and 2 µM dorsomorphin.

### Differentiation of lung epithelial progenitors from anterior foregut endoderm

Anterior foregut endoderm cells were cultured for 8 days in lung epithelial progenitor differentiation medium containing the same basal medium and supplements as described above, with the addition of 10 ng/ml BMP4, 50 µg/ml L-ascorbic acid, 3 µM CHIR99021, and 100 nM retinoic acid.

### Differentiation of proximal lung organoids from lung epithelial progenitors

On days 14–15, lung epithelial progenitors were dissociated into single cells using 0.05% trypsin–EDTA. Cells were subsequently stained with antibodies against CD47 and CD26, and CD47^high^/CD26^low^ cells were isolated by fluorescence-activated cell sorting. Sorted cells were resuspended in 50-µl droplets of growth factor–reduced Matrigel and cultured in proximal lung organoid differentiation medium containing the same basal medium and supplements described above. The medium was additionally supplemented with 100 ng/ml FGF10, 250 ng/ml bFGF, 50 µg/ml L-ascorbic acid, 100 nM dexamethasone, 0.1 mM 8-bromo-cAMP, 100 µM 3-isobutyl-1-methylxanthine (IBMX), and 10 µM Y-27632.

### Forskolin-induced swelling assay in proximal lung organoids

CFTR function was assessed by measuring forskolin-induced swelling of HLOs, as described previously (10). Organoids were treated with or without 10 µM forskolin, and swelling was monitored by time-lapse microscopy. For compound testing, organoids were pretreated with pharmacological agents according to the experimental design for 24 h prior to forskolin stimulation. Tested compounds included the SGLT1 inhibitor Mizagliflozin and KGA-2727, the dual SGLT1/2 inhibitor phlorizin, and CFTR modulators elexacaftor, tezacaftor, and ivacaftor. The 1x ETI concentration equals 3 µM elexacaftor, 3 µM tezacaftor, and 100 nM ivacaftor. Changes in organoid size were quantified over time and used as an index of CFTR-dependent fluid secretion.

### Immunofluorescence staining

Cells were fixed with 4% paraformaldehyde in PBS for 10 min and permeabilized with 0.5% Triton X-100 in PBS for 5 min at room temperature. After blocking, cells were incubated with primary antibodies against TP63 (1:100; Biocare Medical, #CM163A) or EpCAM (1:200; Thermo Fisher Scientific, #12-9326-42) for 1 h at room temperature. Following washing, cells were incubated with Alexa Fluor 488-conjugated secondary antibody (1:200; Thermo Fisher Scientific, #A11029) for 45 min at room temperature. Nuclei were counterstained with DAPI, and images were acquired using confocal microscopy.

### Western blot analysis

Equal amounts of protein lysates from cultured organoids were separated by SDS-PAGE and transferred onto polyvinylidene difluoride (PVDF) membranes. Membranes were blocked with 5% (wt/vol) skim milk in TBST for 1 h at room temperature and incubated overnight at 4°C with primary antibodies against SGLT1 (1:1000; Cell Signaling Technology), and GAPDH (1:10,000; Proteintech, #10494-1-AP).

### Statistical analysis

Statistical analyses were performed using Prism 10 (Graphpad Software, Inc., La Jolla, USA). Two-group comparisons were analyzed by the unpaired two-tailed *t* test for normal distribution. Multiple group comparisons were analyzed by one-way ANOVA followed by Dunnett’s multiple comparisons test. *P* value less than 0.05 denoted the presence of a statistically significant difference. Each horizontal bar represents the mean value of the group. .

## Data availability

All data are presented in the figure.

